# PointillViz: an extensible workbench for dynamic exploration and AI-enhanced analysis of spatial omics data

**DOI:** 10.64898/2026.12.02.770895

**Authors:** Alireza Gargoori Motlagh, Lou Lena Blaser, Ethan Chunzhi Xu, Jack Cloud, Elaine Kouame, Omar Valdez, Adrian Erlebacher, ImmGenMaps Group, Miguel Reina-Campos, Gioele La Manno

## Abstract

Converting spatial omics data into biological discovery requires an iterative process of exploration, hypothesis identification, and quantitative analysis. This process is supported by a constellation of community-developed methods and can be augmented by the use of artificial intelligence. Here, we introduce PointillViz, a scalable and extensible workbench designed to facilitate biological discovery by unifying interactive data visualization and quantitative analysis across spatial scales, tissue volumes and molecular modalities. PointillViz serves an open registry of community-driven tools that extend its built-in features and provides dedicated in-app support for AI agents to explore data, leverage existing methods and write new analyses. Together, these capabilities establish a platform that can evolve alongside the needs of the scientific community and advances in artificial intelligence. PointillViz is available at pointillviz.com.

---

Discovery in spatial omics is an iterative process of observation and measurement. A pattern seen in a tissue prompts a measurement that sends the analyst back to re-examining the sample. Such work requires an intuitive workbench where the tissue stays in view and the instruments that measure it are within reach, yet observing and measuring are usually split between separate environments. Viewers such as Vitessce^1^ and TissUUmaps^2^ render the data interactively, while frameworks such as Squidpy^3^ and Giotto Suite^4^ analyze them in code. However, switching between environments scales poorly as datasets reach millions of cells^5^, include multiple dimensions^6^, several molecular layers^7^, and require various software with complex compatibilities. In addition, the rapid pace of adoption^8^ and technology development coupled to the broad diversity of questions that arise from analyzing this high-information content datasets raise the need for a new type of platform.

We developed PointillViz as an extensible workbench in which a viewer, interoperable measurements, built-in analyses, a tool repository and an interactive AI assistant are integrated within a single local browser environment to facilitate the exploration and analysis of spatial omics data (**Fig. 1a,b**). PointillViz embraces a community-driven approach to continually expand the repertoire of analytical and visualization tools, while support for AI agents enable users to leverage this growing ecosystem and develop new analyses tailored to their scientific questions. A feature-by-feature comparison with Vitessce, TissUUmaps, CELLxGENE^9,10^ and Xenium Explorer^11^ highlights the range of analyses that PointillViz brings together in a single session (**Fig. 1b**).

**Figure 1.**
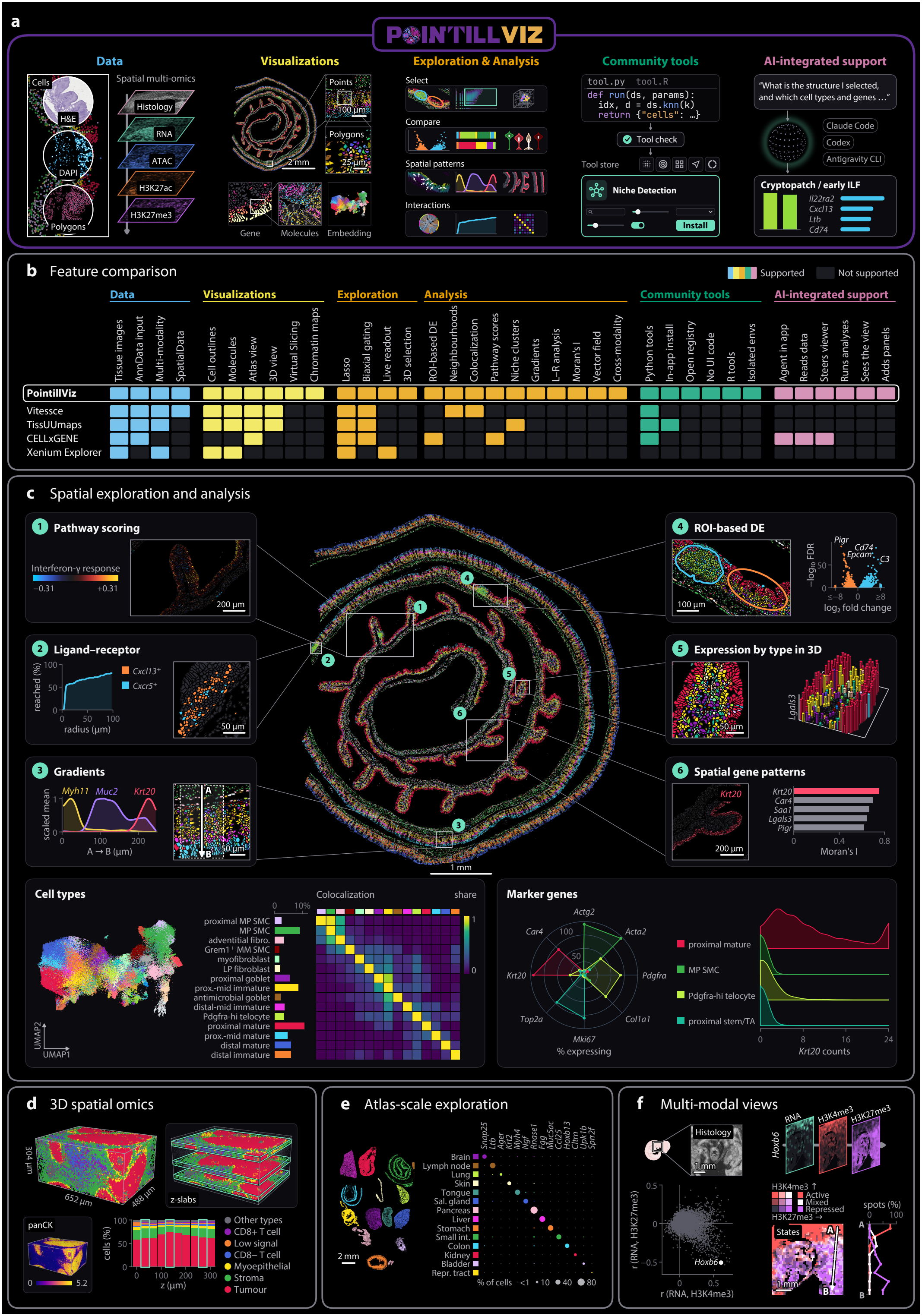
Interactive visualization and analysis of spatial omics data in PointillViz. **a**, Schematic of data layers, views, analyses, community tools, and the AI assistant. **b**, Feature table of PointillViz and four other tools for spatial omics data against 36 features in six groups, coloured as the columns of (a). Coloured tile, the tool has the feature; dark tile, it does not. **c**, Mouse colon Xenium section prepared as a Swiss roll, coloured by cell type. Numbered fields: per-cell Hallmark interferon-*γ* response score (1), ligand–receptor proximity curve (2), expression profiles of three genes along a line (3), two-region of interest compared by their gene expressions as a volcano plot (4), 3D expression landscape of one genes, each cell is raised by the expression of the gene and colored by its cell type. (5), and Moran’s *I* ranking with local clusters of the top gene, Krt20 (red; 6). Below, whole-section cell types (UMAP, cell-type composition and colocalization heatmap) and marker genes (radar plot of marker detection for various genes and ridgelines of gene expression in the same four cell types). **d**, A HER2-positive breast tumour imaged in three dimensions by imaging mass cytometry^6^. The panel shows cell types, three tissue slabs, pan-cytokeratin (panCK) expression and cell-type composition along the *z* axis. Outlined bars mark the three slabs. Grey denotes other cell types. **e**, Multi-organ tissue microarray (Xenium 5K; 14 mouse organs): the slide coloured by organ, and a dot plot of one marker gene per organ (dot area, share of cells detecting it; colour, organ; grey, under 1%). **f**, Multi-modal analysis of Spatial-Mux-seq E13 embryo^7^: histology of the section (drawing from Servier Medical Art, CC BY 4.0), maps of *Hoxb6* expression and histone marks at its locus, comparison of gene-level RNA–H3K4me3 and RNA–H3K27me3 correlations, chromatin states as a function of the two histone marks, and their change of shares along A (neural tube) to B (head) path.

Such an extensible workbench must accommodate large-scale datasets that vary in technology, dimensionality and modality. PointillViz addresses this diversity through standardized data models, and the challenges of scale through a custom compact binary encoding and on-demand data retrieval (Methods). Datasets are imported from AnnData^12^ or SpatialData^13^ by mapping their coordinates, annotations and molecular layers onto a unique cell index, so that every view, analysis and selection refers to the same cells (**Supplementary Fig. 1a,b**). To ensure efficient and fast exploration within the browser, each feature (e.g., a gene, protein, or chromatin signature) is retrieved on demand, images, cell outlines and molecules are tiled at several resolutions, and measurements that follow the view are computed in the browser at every frame, while whole-dataset analyses run directly on the computer that stores the data (**Supplementary Fig. 1c** and Methods). These optimizations enable exploration of multi-million cell datasets with multiple data layers. In benchmarks against Vitessce and TissUUmaps, PointillViz opened a 10-million-cell dataset in 4.4 s and displayed a newly selected gene in 0.65 s, with comparatively low memory and disk usage (Methods). The same design supports two-dimensional sections with histology, segmentation and molecules (**Fig. 1a,c**), three-dimensional volumes that can be orbited and sliced (**Fig. 1d**), multi-section datasets or atlases (**Fig. 1e**), and sections profiled in several molecular modalities (**Fig. 1f**).

Rather than a static data display, PointillViz allows iterative exploration of gene expression changes across tissue regions by enabling live data viewing, so that a drawn region can be moved, resized or reshaped while its composition, expression and scores update on every frame (**Fig. 1c**; **Supplementary Fig. 2a**). For example, on a Xenium^14^ section of the mouse colon, a drawn region returns its cell type composition and the genes most enriched in it (**Supplementary Fig. 1d**). Drawing a second region automatically generates a comparison to reveal differences in gradients of molecules and cellular identities (**Fig. 1c**). Users can then export the selected cells, together with annotations and measurements generated in PointillViz, in standardized formats for further analysis in code (**Supplementary Fig. 1d**). Measuring a region interactively allows for a pattern to be explored before the analysis is concluded (Methods).

Data can be interrogated with more than 30 built-in visualization and analytical tools, from colocalization and enrichments to spatial autocorrelation, pathway scoring, and spatially-informed ligand-receptor scoring, which are computationally optimized, run on request and can be projected back on the tissue, all without leaving the workbench (**Fig. 1b,c**; **Supplementary Fig. 2a–f** and Methods). The collection of tools also adapt to the data type. In multi-omics sections^7^, maps of one gene are correlated across modalities, cells are classed by the gene’s chromatin states and all genes are ranked by how closely their expression follows their chromatin state (**Fig. 1f**; **Supplementary Fig. 2d–f**); in volumes such as a breast tumour^6^ and a gastrulating embryo^15^, slabs and planes of any orientation cut through the tissue, composition and expression are charted along any axis and spherical selections are compared (**Fig. 1d**; **Supplementary Fig. 3a**); and in atlases, different tissues or experimental conditions can be compared against each other (**Fig. 1e**). Together, these instruments and analyses let a pattern be measured in the same view where it is observed, across the many types of spatial omics data and the questions they raise.

Rather than a comprehensive fixed toolkit, we envisioned PointillViz as the ideal platform to host an expansible tool store, contributed for and by the community, as a more adaptable and future-proof approach to address questions that have not yet been asked. However, building standardized graphical interface for a new platform can be a major hurdle. We therefore designed a community tool ecosystem and a hosting website (PointillViz Tool Store) that allows method developers to share their analyses without writing interface code, provide guidelines for AI agents to build tools that follow the PointillViz specification, and allow AI agents to run them in the workbench (**Fig. 2a–c**). Together, we foresee these features will significantly reduce the barrier to entry for tool creation, promote adoption, and accelerate data insights, as the plugin ecosystems have let Fiji^16^ and napari^17^ grow with the bioimaging community.

**Figure 2.**
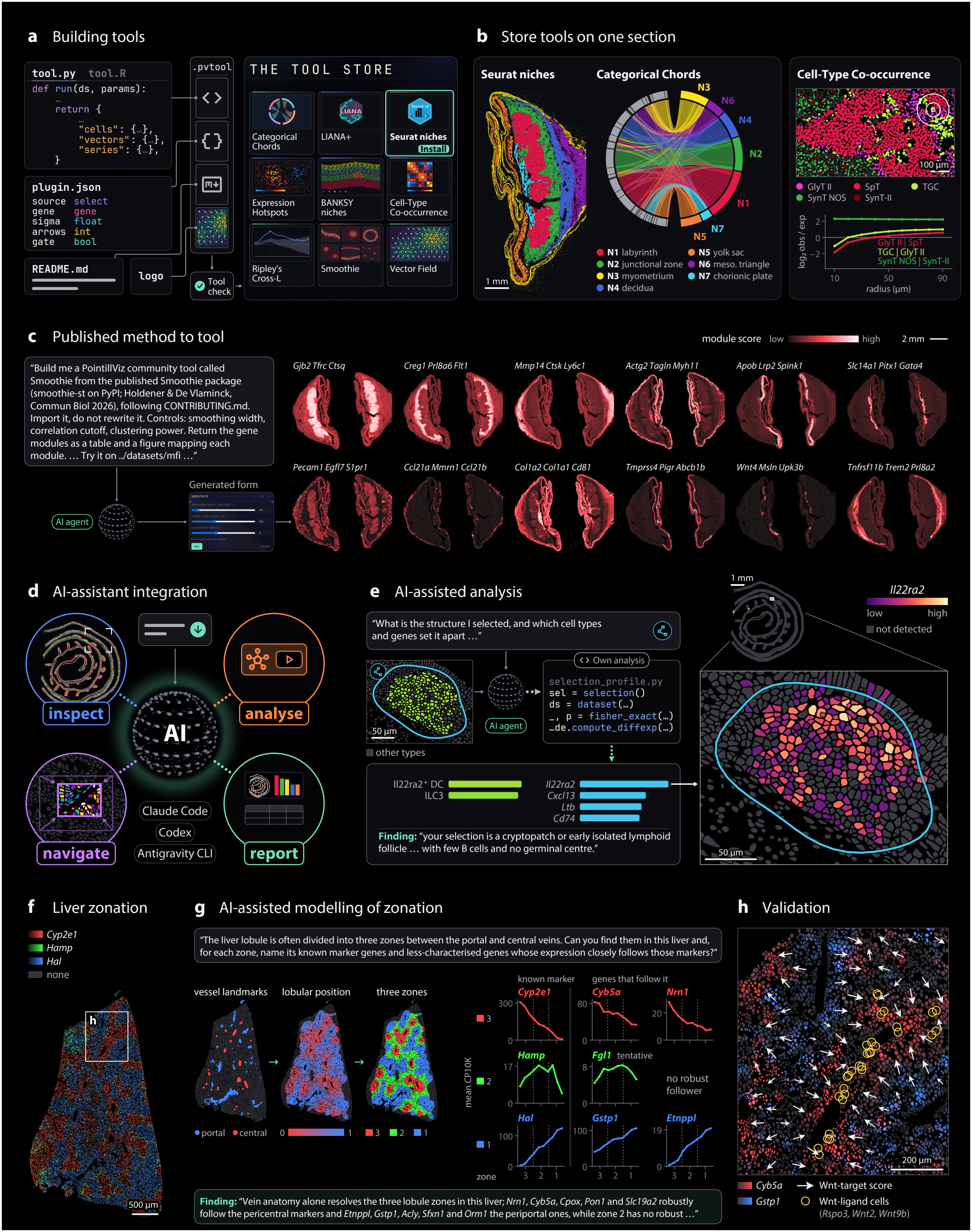
Extending PointillViz with community tools and AI agents. **a**, Schematic of the development and release of a PointillViz community tool. The Python or R code and its manifest undergo automated checks before release. **b**, Plots from three PointillViz community tools applied to a mouse placenta and maternal–fetal interface section (gestational day 16.5, Xenium 5K): *Seurat niches* (meso. triangle, mesometrial triangle), cell types against these niches shown as *categorical chord* plot (ribbon colour, niche) and *cell-type co-occurrence* of three cell-type pairs against radius (rings, three radii on the tissue; NOS, not otherwise specified). **c**, Example of converting a published method to a PointillViz tool: an AI coding agent made *Smoothie*^22^ a tool from the user’s prompt and the built-in guideline for the agent, and PointillViz generated its control form. Maps of 12 of the 47 gene modules it returned on the section of (b), each named by its three most connected genes (colour, module score within each map). **d**, Schematic of the AI assistant: an agent (Claude Code, Codex or Antigravity CLI) that can *inspect* records and the view, *analyse* with spatial analysis and installed tools, *navigate* the viewer and *report* results interactively. **e**, Recorded session with a question about a selection (cyan outline) in a mouse colon section, answered by the agent’s own analysis. Left, the cell types it named (grey, other types); right, its top gene’s expression (grey, not detected); bars, log_2_ ratios of selection to rest of section, with the agent’s summarised response. **f**, Liver section of a tissue array of 14 mouse organs coloured by *Cyp2e1* (red; pericentral, zone 3), *Hamp* (green; mid-lobular, zone 2) and *Hal* (blue; periportal, zone 1)^23,24^, blended where co-expressed. **g**, Recorded session of the AI assistant (Claude Code, claude-opus-5.5) with the question shown. Results are drawn from its saved outputs: the vessel landmarks it found without hepatocyte genes (blue, portal; red, central), the lobular position it gave each cell (0, central; 1, portal), its three zones, and line plots of mean expression along the lobule of each zone’s marker and of the less-characterised genes it found to follow it. Below, its closing sentence, the agent’s recorded conclusion. **h**, Validation of two genes from **g** on one map, *Cyb5a* (red; pericentral) and *Gstp1* (blue; periportal): their expression smoothed over each cell and its 15 nearest neighbors, blended where co-expressed. White arrows, direction in which a Wnt target score^25^ of *Axin2, Lgr5, Tbx3, Lect2, Cyp1a2* and *Cyp2e1* increases (Vector Field tool); yellow rings, cells expressing the Wnt-pathway ligands *Rspo3, Wnt2* or *Wnt9b*, which line the central veins.

At its core, a PointillViz community tool is a flexible Python or R function with a short manifest outlining its parameters, data requirements and output description (**Fig. 2a**). From the manifest, the viewer generates the tool’s controls and draws its results. Tool authors thus need not write interface code, and the same tool adapts automatically to the data within the browser (**Supplementary Fig. 3b** and **Supplementary Fig. 4a,b**). On a section of the mouse placenta and maternal–fetal interface (gestation day 16.5 implantation site with embryo removed), *Seurat niches*^18^ divided the tissue into seven niches that follow its histological layers, *categorical chords* related these niches to the composing cell types, and *cell-type co-occurrence* scored pairs of cell types against distance (**Fig. 2b**). To test the capacity of our system to develop new tools that expand the scope of spatial analysis, we designed methods to quantify the continuity of interfaces between cell types, reconstruct tissue immune networks based on spatial adjacency, and determine whether a cell population forms a continuous structure or disconnected islands (**Supplementary Fig. 4a**). We also built tools that can parse thicker tissue volumes and are able to compare how the cellular connectivity measured in 3D differs from that measured on 20-*µ*m slices. This type of analysis are useful to better understand potential tissue dynamics, such as how T cells might circumvent stromal barriers to find sites of tumor entry (**Supplementary Fig. 4b**).

As AI agents become increasingly embedded in scientific workflows^19–21^, the ability of computational methods to be accessed and operated by agents will likely become as important as their accessibility to human users. PointillViz integrates AI assistance by supporting coding agents that run under the user’s credentials and in their local environment, designed to accelerate onboarding and augment the user’s computational capabilities (**Fig. 2d**). Through the Model Context Protocol (MCP), the agent inspects structured descriptions of the datasets, available tools, current view and selected region of interest, analyzes the data through existing tools or by developing new ones, navigates the viewer, and reports its results to a notebook beside the tissue (**Fig. 2d,e**). Importantly, the system is designed to promote scientific attribution by instructing agents to acknowledge the tools they employ and cite the original methods they implement. For example, in two showcase sessions querying a multi-omics section of the mouse brain, the agent chose an installed tool for one and, finding none suitable for the other, developed its own analysis relating chromatin accessibility to gene expression level (**Supplementary Fig. 4c** and Methods).

In a mouse liver section of a Xenium 5K tissue array, gene maps reveal the known porto-central zonation of the liver lobule, marked here by *Cyp2e1, Hamp*, and *Hal* genes^23,24^ (**Fig. 2f**). Prompted by the user, and equipped with the built-in set of skills for AI agents within PointillViz, the AI assistant placed the zones independently from the vessel anatomy, and identified genes whose expression follows these markers across the lobule’s zonation (**Fig. 2g**). These genes can then be checked in place, against the gradient of a Wnt target score^25^ that the vector field tool traces towards the central veins (**Fig. 2h**). A second case study reads the Hox gene programs along the proximal–distal axis^26^ of a rolled mouse colon. The regional comparison of its two ends separated *Hoxb5* proximally from *Hoxb13* distally, and the beeswarm plot tool compared their expression across cell types. In parallel, the AI-assistant unrolled the colon using the smooth muscle spline to independently recover the same proximal-to-distal order of Hox genes (**Supplementary Fig. 5**). Users can also develop tools with their own coding agents by following the PointillViz guidelines. These agents can use locally hosted language models when sensitive data must remain within an institution. Using these guidelines, we created a spatial ridgeline map of gene expression (**Supplementary Fig. 6**) and adapted Smoothie^22^ to identify gene co-expression modules in PointillViz (**Fig. 2c**).

PointillViz brings data, analytical methods, and AI models into a unified and adaptable workbench that draws on tools developed by the spatial omics community. It sits at the interface between upstream data processing and downstream specialized analyses, leaving tasks such as segmentation, registration and cell type annotation to established workflows. As AI makes it easier to write tools on demand, shared scientific workbenches can help sustain the standards of a field. In PointillViz, researchers and AI agents can reuse established implementations, give credit to the scientists who developed them, and build new analyses on the same infrastructure optimized for interactive exploration of tens of millions of cells. PointillViz is available at github.com/lamanno-epfl/PointillViz and pointillviz.com.

## Methods

### PointillViz browser and server architecture

The architecture of PointillViz follows three principles. First, every dataset is converted once into a standardized data model, regardless of its technology, its dimensionality or the number of its sections and modalities. All measurements, views, selections and analyses use a common cell index, as do community tools (analyses that anyone can write and share, see *PointillViz community tools*) and the AI assistant (see *AI assistant*). Second, data are read on demand. The browser needs only the coordinates and annotations of the cells to draw a dataset, and reads each gene, image, outline or molecule when it is displayed. Third, computation is divided between the browser and a server (**Supplementary Fig. 7a**). A web page in the user’s browser renders the cells with the GPU-accelerated deck.gl framework^27^ on WebGL 2 (https://www.khronos.org/webgl/), in a two-dimensional view for sections and a rotatable three-dimensional view for datasets with three-dimensional coordinates, here called volumes, and computes the measurements that follow the view at every frame. A Python server on the machine that holds the data sends the page and the dataset files, and runs data import, the analyses that need the whole dataset, community tools and the AI assistant. The server accepts only local connections. Access from a browser on another machine requires the user to set up port forwarding.

### Data import and expression matrix storage

At import, PointillViz reads the structure of an AnnData file^12^ or a SpatialData store^13^ and proposes which of its fields hold the cell coordinates, annotations, expression matrix and other data. The user can edit this mapping before the data are converted (**Supplementary Fig. 1a**). The mapping covers coordinates in two or three dimensions, categorical and numeric annotations of the cells, the expression matrix, embeddings, other per-cell matrices such as protein panels, and additional modalities measured on the same cells. From a SpatialData store, the cells are read from its table, images from its image elements, cell outlines from its shapes or segmentation masks, and molecules from its points, each aligned by the coordinate transformation stored with it. Datasets of multiple sections, such as atlases or tissue arrays, are imported from a folder of harmonized files, one per section. The browser provides the option to load the selected sections or as whole, in full detail or as uniform subsample of a size the user chooses, to further enhance response time in very large datasets (**Supplementary Fig. 1c**).

Each dataset is then converted into its own folder of binary files, described by a metadata manifest and indexes, in a layout designed to minimize what a view must read and hold in memory (**Supplementary Fig. 7b**). Each cell is stored as a short record of fixed size holding its coordinates and annotations, which the browser loads directly into the numeric arrays it draws from. Only these records, the metadata and the indexes are fetched when a dataset opens, so the opening time and the memory of the page grow with the number of cells and not with the size of the expression matrix. The expression matrix is stored gene by gene (or feature by feature in general), because a view shows only genes requested by the user across all cells. The block of a gene holds only the cells that express it, each as the distance to the previous expressing cell and its count. For integer counts, both usually fit in one byte each and the rare larger ones are kept apart at full size, so an entry takes about two bytes, against eight in a sparse matrix with 32-bit indices and values. An index gives the position and length of each block, so showing a gene takes a single HTTP byte-range request for that block alone, whose size depends on the number of expressing cells and not on the number of genes, and which is decoded in a single pass. Other per-cell matrices are stored column by column and additional modalities in the same layout as genes. The browser keeps only recently shown genes in memory, and analyses on the server read the same files through memory mapping, decoding the genes they need in groups rather than loading the whole matrix. On ten million cells, the converted files take 5.6 GB, and a dataset opens in 4.4 s and shows a new gene in 0.65 s (**Supplementary Fig. 8b**).

### Spatial alignment and tiling of images, outlines and molecules

Images stored in the AnnData file, SpatialData, or provided as TIFF, OME-TIFF^28^, OME-Zarr^29^, PNG or JPEG files are converted in parallel into multiresolution tile pyramids, one per channel or color image. Each image is aligned to the cells by a scale and offset or by an affine transformation, and an optional pixel size converts the coordinates of cells, images, outlines and molecules to micrometers. Cell and nucleus outlines are taken from polygons stored in the file, from shapes in a SpatialData store or from segmentation masks, and stored in tiles at several levels. The viewer uses the cell index to match each outline to its cell color. Tables of detected molecules, in Parquet (https://parquet.apache.org) or CSV format, are written both grouped by gene and as tiles at several resolutions. Reading only the first molecules of a gene, or only a coarser level of tiles, therefore gives a uniform random subsample of the molecules. The browser fetches only the tiles that cover the view and contain data, at the resolution that matches the zoom (**Supplementary Fig. 1c**). Images, outlines and molecules can also be added after conversion, so that an immunofluorescence or other multiplexed image of the same section, acquired after the spatial assay, is displayed together with its cells.

### Tissue maps and cell embeddings

The viewer was designed to display the tissue as a map of its cells, on which any stored or computed quantity can be shown. Cells are coloured by cell type at any level of a cell-type hierarchy, by niche or by any other categorical or numeric annotation, by the expression of one gene, or by one column of an additional per-cell matrix such as protein intensities. Several genes can be combined as color channels to show where they are co-expressed, and ligand–receptor and pathway scores are shown in the same way (see *Spatial cell communication* and *Pathway enrichment*). A 2.5-dimensional landscape sets the height of each cell to its expression of the selected gene (**Fig. 1c**). The viewer renders tissue images, segmentation outlines and individual molecules as layers aligned to the cell map. A stored two-dimensional embedding of the cells, such as a UMAP^30^ or a model embedding, can appear in an inset beside the tissue with the same coloring and live updates. The two views use the same cell indices.

### Region selection, profiling and gating

PointillViz was designed to support measurements at three levels of selection: the current field of view, a user-defined region, or a set of cells selected by expression or another measured feature. As the user pans and zooms, a summary of the cells in view is updated continuously under the lens view. It gives their number, their composition by the annotations, the ratio of each category to its share in the sections in view and the distribution of the displayed values (**Supplementary Fig. 2a**). A structure seen in the tissue is measured by drawing a region around it. The selected region can then be summarized by its cell-type composition and its most enriched genes, and two regions can be analysed comparatively (**Fig. 1c** and **Supplementary Fig. 3a**). Changes across a structure are measured by profiling any displayed feature along a drawn line or curve, or as a function of distance from a drawn outline, providing continuous gradients across paths. Cells can also be filtered by their measurements rather than their position, by thresholds on two measurements in a scatter plot as in flow cytometry gating (**Supplementary Fig. 2c**). A drawn region can be exported with the index of each of its cells, so that it can be matched to the original data (**Supplementary Fig. 1d**).

### Whole-dataset summaries and analyses

We designed the whole-dataset analyses to assess data quality, summarize cell-type composition and gene expression, and identify genes with spatial expression patterns. The quality of detection is checked in a display of the numbers of molecules and genes detected in each cell (**Supplementary Fig. 1b**). Bar charts give the number of cells of each type. Alluvial plots compare two annotations of the same cells, showing how the cells of each category of one are distributed among the categories of the other. Two heatmaps show how cell types are arranged in space. One gives the enrichment of each type in each niche, the other the share of cells of one type that have a cell of another type among their spatial neighbors (**Fig. 1c** and **Supplementary Fig. 2b**). Violin and ridgeline plots compare one gene or measurement between groups. Dot plots give the mean expression of marker genes and the fraction of cells expressing them in each cell type, and radar plots draw marker expression or niche composition as one profile per group. Differential expression between two categories of an annotation is shown as a volcano plot and split violin plots. Genes with a spatial pattern are found by ranking them by spatial autocorrelation, and the area where a chosen gene is concentrated is compared with the annotations and with the areas of other genes (see *Spatial patterns and cross-modality comparisons*). Analyses that need every gene or a neighbor graph, such as differential expression, spatial autocorrelation, colocalization and ligand–receptor scores, run on the server from the stored files when they are requested. The server returns results rather than data matrices and keeps a cache of them, so a repeated request is answered without recomputation.

### Volumes, multi-omics sections and atlases

We designed separate views for volumes, multi-omics sections and atlases. PointillViz displays each view only for the corresponding data type. In volumes, the cells can be grouped by smaller slabs or filtered using their depths below the tissue surface. The volume viewer cuts parallel virtual sections at a user-selected orientation and plots cell-type composition or feature expression for each section along the cutting axis (**Fig. 1d** and **Supplementary Fig. 3a**). For multi-omics sections, we implemented four display modes for comparing maps of the same feature across modalities. The viewer shows the maps individually, side by side, blended as color channels or on either side of a movable divider. It reports the spatial correlation alongside the maps (**Fig. 1f** and **Supplementary Fig. 2d**). For a selected pair of modalities, PointillViz ranks shared features by their cross-modality correlation across cells. For an individual feature, it groups cells by their combined signal levels in the two modalities and maps the difference between the standardized signals (see *Spatial patterns and cross-modality comparisons*). Cell-type composition is compared between the sections of a dataset, and in atlases the user chooses the sections shown and compares composition between groups of sections, such as conditions (**Fig. 1e**). Atlas analyses use all cells in the selected sections, even when the viewer displays a subsample.

Importantly, all results obtained from different tools can be exported into standardized data formats (such as AnnData objects) for further analysis in user’s environment of choice.

### Pathway enrichment

PointillViz scores the activity of a pathway in each cell and maps the score on the tissue. It includes the 50 Hallmark gene sets of the Molecular Signatures Database (MSigDB, release 2026.2)^31,32^, in MSigDB’s human and mouse^33^ versions as built-in pathways. The server also provides search for Reactome^34^ pathways and Gene Ontology (GO)^35–37^ biological processes online, by name or identifier. The gene set of a Reactome pathway is the genes of its participating gene products, including those of its sub-pathways. Reactome pathways are curated in human, so for mouse data each human gene is replaced by its mouse orthologs supported by at least three resources in the HGNC Comparison of Orthology Predictions (HCOP)^38^, with unmatched genes including human genes without a mouse ortholog reported and left out of the score. The gene set of a GO term is the genes annotated to it or to its descendant terms in the dataset’s species, excluding annotations that state that a gene is not involved. A pathway saved from either database keeps its genes, identifier and database release and can then be scored offline later. Saved pathways, the user’s own gene lists and edited copies of Hallmark sets are stored separately for each dataset.

The score is computed in the browser as the gene-set score of Tirosh *et al*.^39^, following its standard implementation in Scanpy’s score_genes function^40^. Genes are ranked by their mean expression over all cells, in an atlas those of the sections shown, and divided by rank into bins that hold equal numbers of genes. From each bin that contains a pathway gene, a fixed number of genes from the non-pathway genes is drawn at random and the union of the draws forms the control set *R*. For the pathway genes *G* found in the dataset, the score of cell *i* is

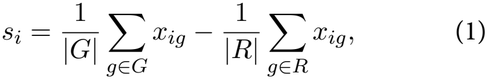

where *x*_*ig*_ is the log-normalized expression of gene *g* in cell *i*. The random draw is initialized from the gene list itself, so scoring the same list again gives the same control genes. Scores are shown on the tissue for one pathway at a time or as a gallery of small maps, one per pathway, computed in the same way.

### Spatial cell communication

We adapted the spatial ligand–receptor analysis in LIANA+^41^ for interactive use. It scores the co-expression of a ligand and its receptor across neighboring cells. Ligand–receptor pairs come from LIANA’s consensus resource, which combines the curated ligand–receptor resources of OmniPath^42^. A pair is used when all its genes are measured in the dataset, with expression on the log1p(CP10K) scale (see *Differential expression and cell-type abundance*). The expression of a ligand or receptor made of several subunits is the lowest expression among its subunits in the cell, as in LIANA+.

A pair is scored by two spatial measures, signaling and proximity. Signaling is measured by the bivariate Moran’s *R* of SpatialDM^43^, as in LIANA+,

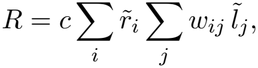

where 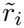 and 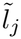 are the receptor expression of cell *i* and the ligand expression of cell *j*, centered within each section and scaled to unit norm over all cells, *w*_*ij*_ is the weight of cell *j* among the neighbors of cell *i*, which are other cells of the same section, and is zero for all remaining cells, and the constant *c* = *n*/ ∑_*ij*_ *w*_*ij*_ scales the weights to sum to the number of cells *n*. The neighbors of a cell are its *k* nearest cells, each with weight 1/*k*, or the cells around it weighted by a kernel of their distance (radial basis function, exponential, or linear), weights below a chosen cutoff being set to zero. *R* is positive when cells with high receptor expression tend to have neighbors with high ligand expression. Its two-sided *P* value comes from the analytic null distribution of SpatialDM or from permutations of the cells within each section, and pairs whose ligand or receptor is detected in fewer than a chosen share of the cells can be left out. Each cell’s term 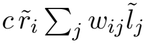 is mapped on the tissue, and the terms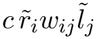, summed over the cells *j* of each sending type and the cells *i* of each receiving type, give a matrix of sending by receiving cell types.

PointillViz can also display the local co-expression scores described in LIANA+^41^. The local Moran score uses section-standardized expression and pairs ligand in the central cell with receptor in its neighbors and, conversely, receptor in the central cell with ligand in its neighbors. Other options include weighted cosine similarity, Jaccard index, Pearson and Spearman correlations, masked Spearman correlation, and weighted or normalized products. An optional mask retains local scores only where both ligand and receptor expression in the neighborhood exceed their respective section means. With this option, the global test is one-sided (*R >* 0).

PointillViz provides a proximity curve that gives, for each radius, the fraction of receptor-expressing cells with a ligand-expressing neighbor within that distance (**Fig. 1c**). We apply a user-selected expression threshold and measure the distance from each receptor-expressing cell to the nearest other ligand-expressing cell in the same section. At a selected radius, PointillViz maps the receptor-expressing cells with such a neighbor and counts them by receiving and sending cell type. The curve is descriptive and has no *P* value.

Two optimizations make this analysis interactive and leave its results unchanged. The first is to score each pair on demand. When the user selects a pair, PointillViz reads only the expression values for its ligand and receptor genes, so the wait is that of one pair, whatever the size of the resource. The second concerns the analytic *P* value of *R*. It needs the variance of *R* under the null distribution, which depends on the weights only through the sums 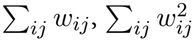 and ∑_*ij*_ (*WW* )_*ij*_, where *W* is the matrix of the weights. LIANA+ stores *W* as a dense *n × n* matrix and multiplies it by itself, so its memory grows with *n*^2^ and its computing time with nearly *n*^3^. We compute the three sums directly on the sparse neighbor graph, which holds only the weights of each cell’s neighbors. The third sum follows from the column and row sums of *W*, so memory and time grow in proportion to *n*. On a 20,000-cell subset of mouse colon section, PointillViz reproduced the *R* and *P* values of LIANA+, and the *P* value calculation took 37 s with LIANA+ and less than 2 ms with PointillViz. On the whole section of more than 130,000 cells, where the dense matrix of LIANA+ alone would occupy 73 GB, PointillViz scored a pair with its *P* value in less than 0.1 s using less than 30 MB of memory.

### Differential expression and cell-type abundance

Differential expression between two groups of cells is tested on log-normalized (log1p(CP10K)) expression. The groups are two categories of an annotation, such as cell types or niches, two regions drawn in a section or in a volume (**Fig. 1c** and **Supplementary Fig. 3a**), or two values of a property of whole sections, such as a condition. Every gene detected in either group is tested by the two-sided Wilcoxon rank-sum test over the cells, with the normal approximation corrected for ties. When the two groups are spread over several sections, the sections are used as replicates instead, each contributing the mean expression of each group. Two categories of an annotation are then compared by a two-sided paired *t*-test on the per-section differences between their means, over the sections that hold at least ten cells of each, provided there are at least three such sections; otherwise the cells are compared by the Wilcoxon test. Two values of a section property are compared by Welch’s *t*-test on the sections’ means, with at least two sections on each side. *P* values are adjusted for multiple testing over the tested genes by the Benjamini–Hochberg procedure. The fold change follows Scanpy implementation^40^,

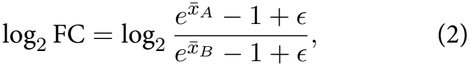

where 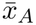 and 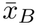 are the means of the log-normalized expression of the gene over all cells of each group (with sections as replicates, the means of the sections’ means), and *ϵ* is a small pseudocount. We also provide for the user the option to raise the threshold of minimum total counts for cells when two categories are compared.

A drawn region is summarized by the share of each cell type among its cells and by the log_2_ ratio of this share to the expected share of the type. The same summary is updated live for the cells in the field of view as the user pans and zooms, with a z-score of the number of its cells in view against a binomial draw with those shares (**Supplementary Fig. 2a**). For a drawn region, the genes detected in the cells are also ranked by their fold change between the region and the other cells of the section.

In an atlas, the abundance of each cell type is compared between two groups of sections, which can be defined by an annotation of the sections such as the experimental condition, with the sections as replicates. The test covers the cell types that reach a minimum share in one of the groups. The share of a type among the cells of each section is transformed to the empirical logit, and the two groups are compared by a two-sided Welch’s *t*-test. *P* values are adjusted over the cell types by the Benjamini–Hochberg procedure, and the effect size is the log_2_ ratio of the mean shares of the two groups.

### Spatial patterns

A profile along a drawn path, a line or a curve, is computed from the cells within a chosen distance of the path (**Fig. 1c**). Each cell takes the position of its nearest point on the path, the path is divided into bins of equal length, and each bin gives the mean of the profiled quantity over its cells. This quantity could be the value of a gene in the dataset, another measurement of the cells, or the share of the cells in one cell type or niche. For a closed outline, the position of a cell is its distance from the outline, outward or inward, and a profile is computed in each angular sector around the outline. Profiles can be smoothed by a Whittaker smoother, which penalizes the curvature of the profile with a weight set by the user.

The enrichment of a cell type in a niche is log_2_[(*O* + 1)/(*E* + 1)], where *O* is the number of cells of the type in the niche and *E* the expected number if cell types and niches were independent within each section, summed over the sections (**Supplementary Fig. 2b**). The colocalization of one cell type with a second is the share of the cells of the first that have at least one cell of the other type among a chosen number of their nearest neighbors, or within a chosen radius, in the same section (**Fig. 1c**).

Genes can also be ranked by their spatial autocorrelation, measured by Moran’s *I* (**Fig. 1c**),

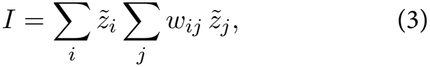

where 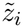 is the log-normalized expression of the gene in cell *i*, centered within its section and scaled to unit norm over the cells, and *w*_*ij*_ are the row-standardized weights of the graph that links each cell to its *k* nearest neighbors within its section, in two or three dimensions. Its two-sided *P* value comes from the normal approximation of the distribution of *I* under random assignment of the values to the cells of each section, and is adjusted by the Benjamini–Hochberg procedure. With one section this is the Squidpy implementation^3^; with several, the mean and variance of *I* under this null are sums over the sections.

### Cross-modality comparisons

In multi-omics datasets, the maps of one feature in two modalities are compared by Pearson’s *r* and Lee’s *L*. Pearson’s *r* compares the two maps cell by cell, while Lee’s *L* compares their neighborhood-weighted means (**Supplementary Fig. 2d**). We compute the two statistics as

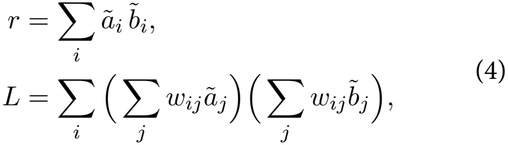

where *ã*_*i*_ and 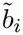 are the values of the two maps in cell *i*, centered within each section and scaled to unit norm.

A further analysis compares two chosen modalities in three ways. First, the features present in both modalities, and detected in at least a minimum share of the cells in each, are ranked by *r*, from the most positively to the most negatively correlated (**Fig. 1f** and **Supplementary Fig. 2f**). Second, for one feature, the values of each modality are divided at their tertiles into low, middle and high, and each cell is assigned to one of the nine combinations. When one modality is chromatin accessibility or an active histone mark and the other a repressive mark, the combinations high with low, low with high, high with high and low with low are named active, repressed, mixed and unmarked (**Fig. 1f** and **Supplementary Fig. 2e**). Third, each of the two maps of one feature is standardized to zero mean and unit variance across cells, and the difference between them is shown on the tissue. It marks the cells in which one modality is high within its own range and the other is not, for example where chromatin is accessible and the RNA is low.

### PointillViz community tools

A community tool is an analysis or visualization that a developer can share for others as an add-on plugin in PointillViz to run on their own datasets. The developer packages the tool’s Python or R function with a manifest and the files from which the package manager pixi (https://pixi.sh) builds its software environment (**Fig. 2a**). The manifest declares the tool’s parameters, the metadata a dataset must hold for the tool to be available on it (*e*.*g*. cell types or two-dimensional coordinates) and the kinds of results it returns.

When a user opens the tool, PointillViz builds the input form from the manifest and populates the gene searches and menus from the current dataset. The developer therefore needs no separate interface code. The function returns results of the declared kinds, which PointillViz displays with its own plots, including spatial per-cell values and categories shown as cell colors on the tissue. Separate figures, tables, and text summaries can also be shown beside the tissue. Static figures, files to download and self-contained web pages let a tool add a figure style or an interactive display that PointillViz lacks, without changes to PointillViz.

### Tool registry and PointillViz Store

PointillViz tool registry is a public repository that holds the source files for each PointillViz community tool and an index of releases available for installation. We designed it so that developers can publish their methods in one place and researchers can find them through the PointillViz Store and install them in the workbench (**Fig. 2a**). The repository (https://github.com/lamanno-epfl/pointillviz-registry) contains one folder per tool and a development kit with the data-access library and automated checks. The tutorial (https://store.pointillviz.com/publish/) and its guidelines (https://github.com/lamanno-epfl/pointillviz-registry/blob/main/CONTRIBUTING.md) explain how to write, check and publish a tool in Python or R, and the development kit creates a working template for a new tool from the command line.

The registry currently holds various tools for different types of analyses. *Neighborhood composition and mixing* measures how mixed the cell types around each cell are. *Cell-Type co-occurrence* scores how often two cell types lie within a given distance of each other compared with random placement, and *Categorical chords* shows such enrichments, or the overlap of two annotations, as chord diagrams. *Cell-type contact network* counts the contacts between cell types in space and draws them as a network of cell types corrected for the abundance of each type (**Supplementary Fig. 4a**). *Conditional contact odds* fits a model of the type of each cell given the composition of its neighborhood and reports how strongly two cell types are associated once the rest of the neighborhood is taken into account. *Ripley’s cross-L function* gives the distances at which one cell type clusters around or avoids another. *Interface coherence* asks whether two cell types meet along continuous fronts, and *Cell-type percolation* asks whether a cell type forms one connected mass (**Supplementary Fig. 4a,b**). *Tissue permeability* finds the cells that one cell type separates from the tissue surface or from another cell type (**Supplementary Fig. 4b**). *Expression hotspots* maps the local Getis–Ord 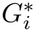 statistic of a gene, and *Vector field* draws as arrows the gradient of the expression of a gene or of an annotation, after controlled smoothing. *Local cell density* measures how tightly cells are packed, *Ridge map* draws expression or cell density as stacked horizontal profiles across the tissue, and *Beeswarm plot* shows the expression of marker genes across the cells of each group. *BANKSY niches*^44^ and *Seurat niches*^18^ divide the tissue into niches, the first from the expression of each cell and its neighbors and the second from the cell types around each cell. *Smoothie*^22^ groups genes with correlated smoothed spatial patterns into modules.

The same automated checks run on the tool author’s computer, on GitHub when the tool is submitted and in PointillViz before installation. They check the tool’s manifest and files, run the tool at default and extreme parameter values on a small synthetic dataset, validate every result and confirm that the dataset was not modified. The tool store design follows the standards of continuous integration and continuous deployment (CI/CD). Authors submit tools by pull request, and automated jobs on GitHub Actions (https://github.com/features/actions) run the tests of the development kit and the checks of each submitted tool. After a merge, an automated release job publishes it as a GitHub release and adds it to the registry, which lets PointillViz access the newly submitted tools.

PointillViz shows the tools in a catalogue within the application, from which the user installs them. The PointillViz Store (https://store.pointillviz.com) gives each tool a page with its description, parameters, outputs, check report, link to source files, and download link.

### AI assistant

We designed the AI assistant so that researchers can use their own coding agent to investigate questions about the tissue in view. The agent can run built-in analyses and PointillViz community tools, or write and run code when a question calls for a new analysis. The user installs the agent and signs in to it with their own account. The supported agents are Anthropic’s Claude Code (https://code.claude.com), OpenAI’s Codex CLI (https://github.com/openai/codex) and Google’s Antigravity CLI (https://antigravity.google/product/antigravity-cli). Sign-in uses the agent’s own command and the provider’s web page, so PointillViz never asks for, receives or stores a password, API key or token. The server runs the agent as a local process and relays its replies, actions and requests for approval to the assistant’s chat panel in PointillViz.

PointillViz offers the three agents the same set of functions through the Model Context Protocol (MCP, https://modelcontextprotocol.io), an open standard through which applications expose functions to AI agents. Instructions that PointillViz gives the agent at the start of each session describe how datasets are organized, how the tool works, and how to open datasets and save figures. The functions form four groups that inspect, analyse, navigate and report (**Fig. 2d**). Inspection functions describe the datasets and the spatial layout of their cell types, the installed tools and the analyses that the user has already run. Each question to the agent carries a summary of the current view and selection, and the agent can request a full description of the view or an image of it. Analysis functions run the built-in analyses of PointillViz, such as the composition of a region or differential expression between two groups of cells, and installed community tools. When the agent infers that neither a function nor a PointillViz community tool fits for a question, it writes and runs its own Python scripts, which read datasets through the same data-access library as PointillViz community tools (**Fig. 2e**). Navigation functions pan, zoom and rotate the view, show or hide sections, color the cells and change the selection, but only after the user allows the agent to control the view. A reporting function adds figures, tables, text and summary numbers to a notebook, a page beside the tissue that collects the assistant’s results with one entry per question. Each entry keeps the question, a record of the functions called and the approvals given, and the results, each with the dataset it comes from and the script that produced it.

## Data availability

The mouse colon, mouse placenta and maternal–fetal interface sections, and the tissue array of 14 mouse organs are provided as part of ImmGenMaps^45^ and are available at https://doi.org/10.5281/zenodo.24279338. Cell-type abbreviations used in the figures are described in Supplementary Table 1. The three-dimensional imaging mass cytometry tumour of Kuett *et al*.^6^ is available at https://doi.org/10.5281/zenodo.4752030, the Spatial-Mux-seq sections of Guo *et al*.^7^ in the Gene Expression Omnibus under accession GSE263333, and the cycleHCR E7 embryo with the publication of Gandin *et al*.^15^.

## Code availability

PointillViz is available at https://github.com/lamanno-epfl/PointillViz, and its webpage at https://pointillviz.com. Detailed tutorials and guidelines are provided at https://docs.pointillviz.com. The community tools are distributed through the PointillViz Store (https://store.pointillviz.com), and their registry, with the development kit and the guide for writing a tool, is at https://github.com/lamanno-epfl/pointillviz-registry.

## Acknowledgements

We thank the members of Gioele La Manno and Miguel Reina-Campos labs, as well as ImmGenMaps participating members for their feedback and support. The preparation of the mouse placenta and maternal–fetal interface samples was supported by the National Institutes of Health (NIH) grants R01AI150191 and R37AI198470. Generation, preparation and profiling of the mouse multi-tissue array were done by The Immunological Genome Project Consortium, which is supported by the NIH grant R24AI072073. A.G.M. and G.L.M. are supported by the ISREC TANDEM Grant. G.L.M. acknowledges support from the Swiss National Science Foundation through the NeurAIMA project grant (CR00-5-242866) and the LipNeus Starting Grant (TMSGI3_218393), and from the European Research Council through the MOVIOLA Starting Grant (101221782). Members of the Reina-Campos lab are supported by the Colorectal Cancer Alliance (Grant #10092025), the Keck Award (W.M. Keck Fdn. Medical Research Program), The Conrad Prebys Foundation (Grant #1640), and the NIH grant R01AI201651.

## Author contributions

A.G.M. developed the idea, designed and implemented the framework, performed the corresponding analysis, curated datasets, made the figures, and wrote the paper. L.L.B. designed and refined different modules of the framework. E.X. performed data processing and curation. J.C. contributed a community tool to the PointillViz Store. A.E., E.K. and O.V. prepared the mouse placenta and maternal–fetal interface samples and provided cell and tissue region annotations and interpretation. A.E. revised the draft. M.R.C. generated data, supervised the design of analytical features and the interpretation of biological findings, and wrote the paper. G.L.M. conceived the framework, supervised the design and software development of PointillViz, and wrote the paper. The Immunological Genome Project Consortium includes the larger team that conceptualized and participated in the generation of mouse spatial transcriptomic data included in this study. All coauthors read and approved the paper.

## Competing interests

The authors declare no competing interests.

## ImmGenMaps Group

Collaborator list (in alphabetical order): Abigail Jaquish, Aidan Glina, Alex Monell, Ananda Goldrath, Andrew Michael Leader, Angela Wang, Angelica Rock, Anna Globig, Annabelle Coles, Anne Schaefer, Ben Nguyen, Bhavya Singh, Brian Brown, Brian Kim, Christophe Benoist, Chuck Vanderburg, Daniel Dwyer, David Hoytema, David Zemmour, Deepshika Ramanan, Diane Mathis, Eduard Ansaldo Gine, Gabrielle Blizard, George Payne, Georgii Vdovin, Hadas Tamar Pahima, Harrison Ma, Hongkui Zeng, Jingyu Cheong, Johanna Tingvall-Gustafsson, Joseph Sun, Julie Tellier, Kasia Dobaczewska, Keisha Matthew, Kelsey Bennion, Lara Labarta-Bajo, Leichu Liang, Lindsey Erion Barner, Lizmarie Garcia Rivera, Maria Brbic, Mark Owyong, Masato Hirota, Maximilian Heeg, Maximilian Schaefer, Michael Kunst, Miriam Merad, Muxue Du, Pallav Kosuri, Paul Chak Mou Ngai, Peter Nigrovic, Rachel Niec, Saba Nasiri, Sami Farhi, Sangmun Han, Sara McArdle, Sara Sime, Simon Goldstein, Stephen Nutt, Susan Kaech, Susanne Gamas-Vis, Taras Kreslavskiy, Tingyan (Yist) Yu, Vida Luna, Violante Olivari, Xinjian Cen, Yebin Wang, Zbigniew Mikulski, Zhen Wang.

---

**Supplementary Fig. 1.**
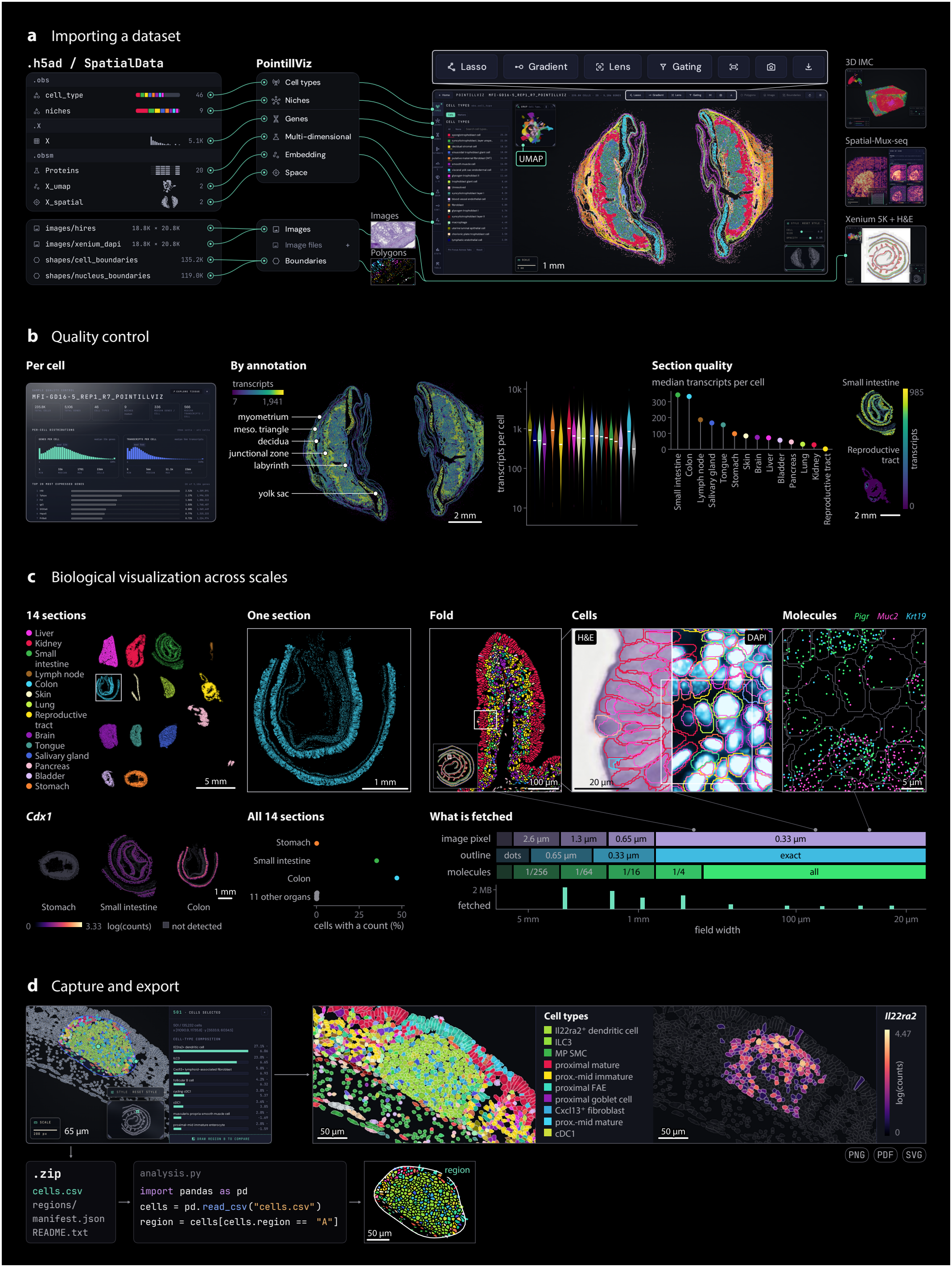
Data import and export, quality control, and visualization across scales. **a**, Importing a dataset: fields of an AnnData file or a SpatialData store are mapped to what the viewer shows, with options to add images and cell boundaries. Centre, application capture of a mouse placenta and maternal–fetal interface Xenium 5K section coloured by cell type, with the exploration and export controls enlarged. Right, other datasets in the viewer: a 3D imaging mass cytometryp tumour, a Spatial-Mux-seq brain section and a Xenium 5K colon section over H&E. **b**, Quality control: application capture of the per-cell summary; transcripts per cell on the placenta and maternal–fetal interface section and as violins for the most abundant cell types (white bars, medians); median transcripts per cell in the 14 sections of a multi-organ tissue array (Xenium 5K), with maps of the highest and lowest sections. **c**, Visualization across scales: the tissue array coloured by organ and its colon section; a mucosal fold of a mouse colon section, its cells (outlines over H&E and DAPI) and molecules of three genes. Below, *Cdx1* expression in three sections of the array on one colour scale (grey, not detected) with the share of cells detecting it in every section, and the image, outline and molecule resolutions fetched at each field width. **d**, Capture and export of a lassoed region in a mouse colon section: application view with the region’s cell-type composition, captured images of the field coloured by cell type and by *Il22ra2* expression, and the exported archive read back in Python.

**Supplementary Fig. 2.**
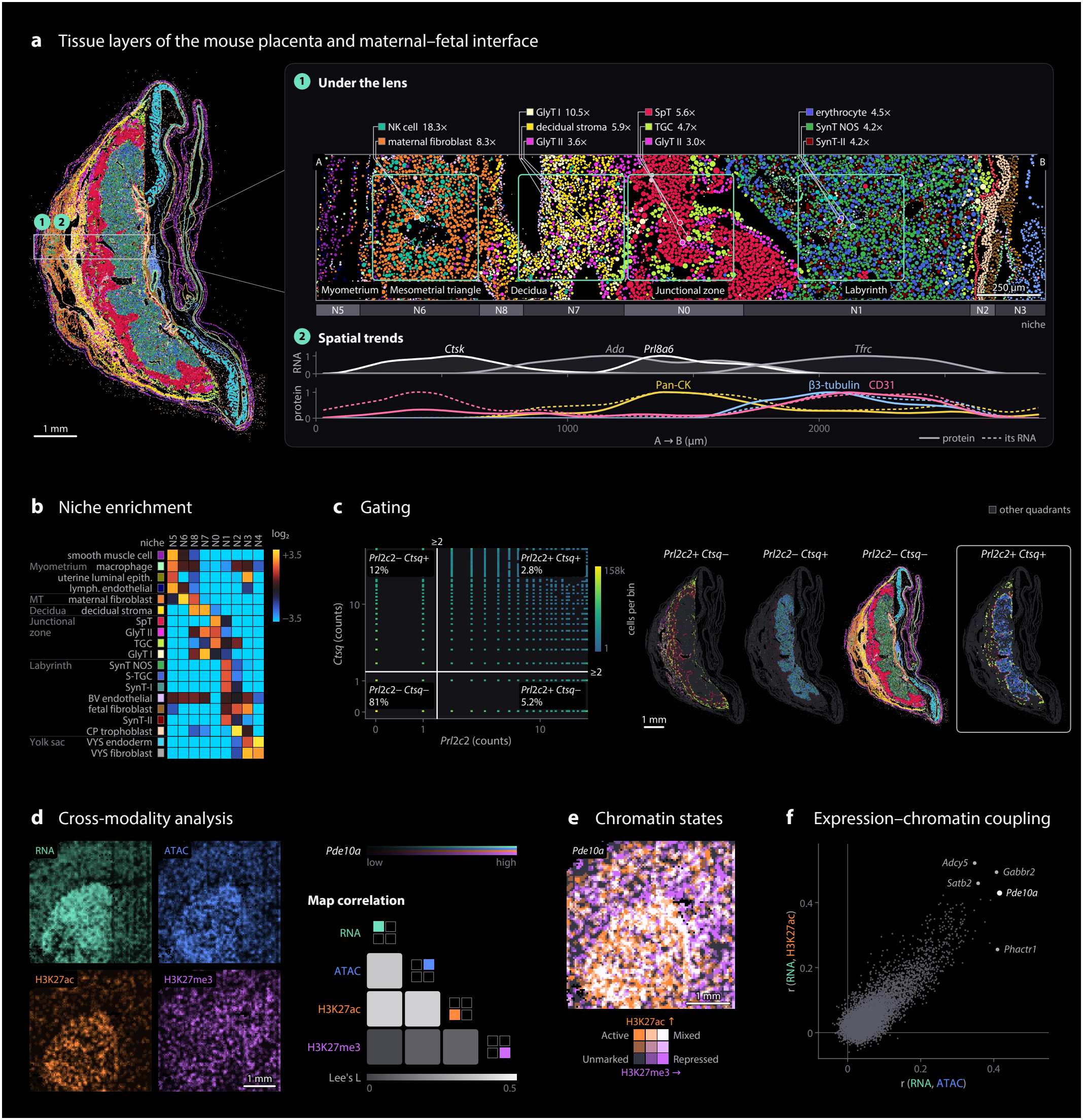
Interactive measurements and built-in analyses in a mouse placenta section and a multi-omics brain section. **a**, Spatial map of the mouse placenta and maternal–fetal interface, coloured by cell type (NOS, not otherwise specified). 1, Enlarged fields along A–B with Lens readouts of cell-type enrichment relative to the whole section and the corresponding niches. 2, Line plots of four niche-marker transcripts (top) and three proteins (solid lines) with their corresponding transcripts (dashed lines) along the same axis. **b**, Niche enrichment: heatmap of the most abundant cell types in the section’s niches (log_2_ observed over expected; MT, mesometrial triangle). **c**, Binned scatterplot of *Prl2c2* and *Ctsq* transcript counts used to gate cells into four quadrants (colour, cells per bin). Spatial maps show the cells in each gate (grey, cells in other quadrants). **d**, Cross-modality analysis of a Spatial-Mux-seq mouse brain section: maps of *Pde10a* RNA, chromatin accessibility (ATAC), and two histone marks (H3K27ac and H3K27me3), and heatmap of the spatial correlation (Lee’s *L*) between every two maps. **e**, Chromatin states of *Pde10a* on the same section: each spot classed by the thirds of its H3K27ac and H3K27me3 signal (Active and Repressed in the colours of the two marks’ maps). **f**, Scatter plot of the correlation across spots between each gene’s RNA and its chromatin accessibility (x) or H3K27ac (y), with *Pde10a* (white) and the top genes named.

**Supplementary Fig. 3.**
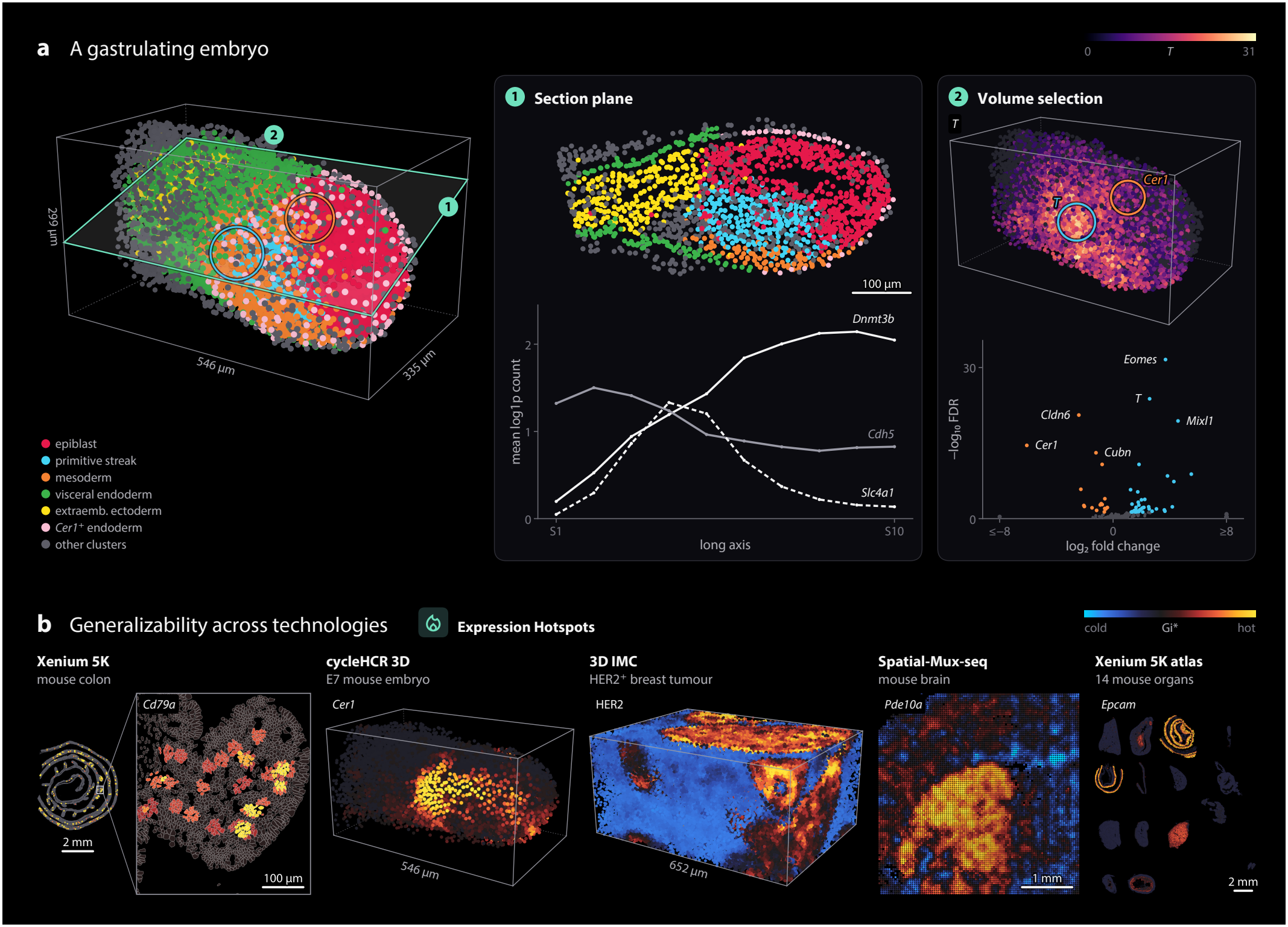
Spatial analysis across tissue dimensions and imaging technologies. **a**, Three-dimensional cell map of an E7 mouse embryo imaged by cycleHCR, coloured by cluster (grey, other clusters). 1, Oblique section and line plot of gene expression along its long axis. 2, Spherical selections around the *T* and *Cer1* expression maxima and a volcano plot comparing the two regions. **b**, One PointillViz community tool, *Expression Hotspots*, run on five datasets from four technologies, Xenium 5K (a section and a tissue array), 3D cycleHCR, 3D imaging mass cytometry, and Spatial-Mux-seq: maps of Getis–Ord 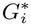 statistic of the gene or protein named on each, from cold to hot spots.

**Supplementary Fig. 4.**
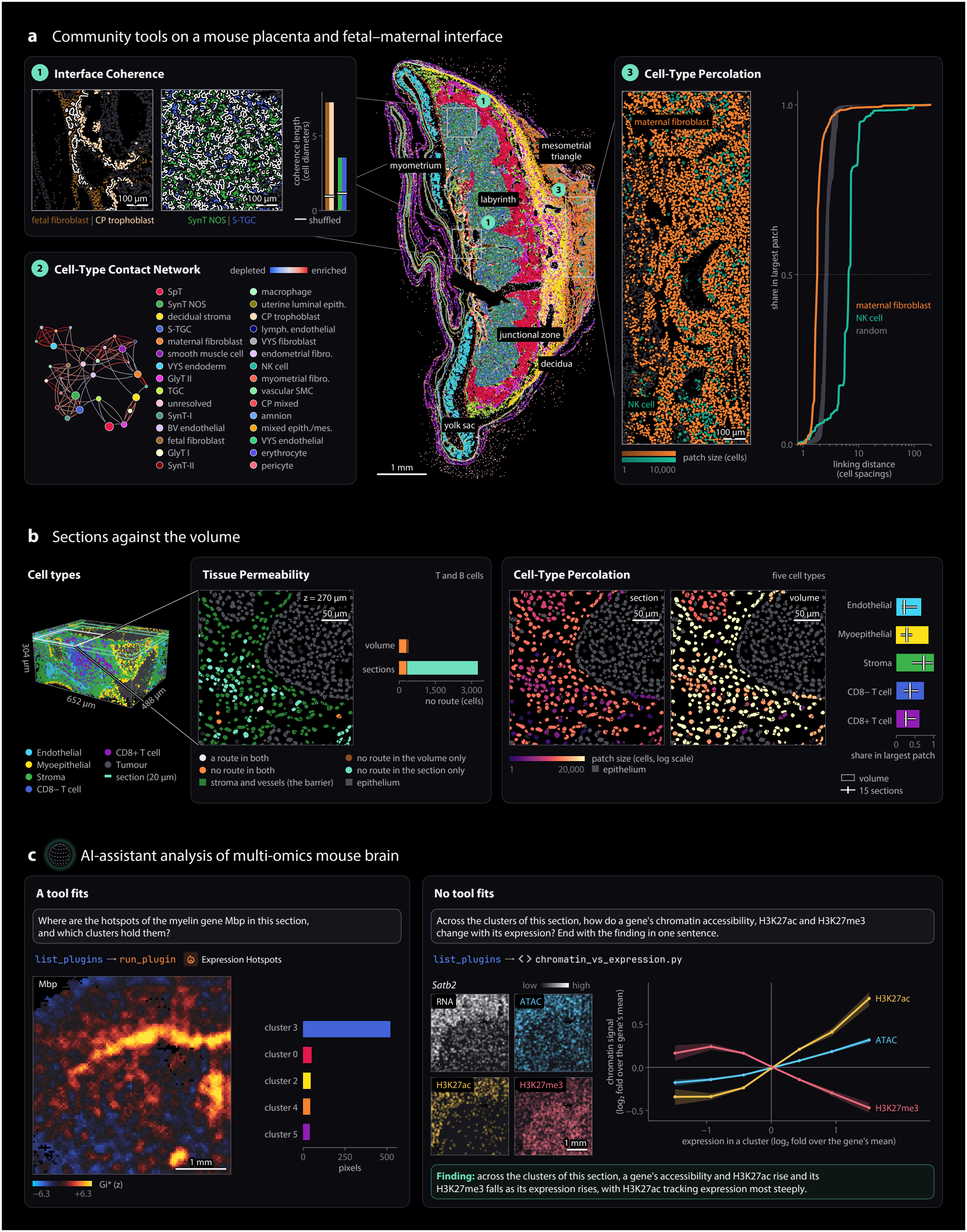
Spatial analysis with PointillViz community tools and the PointillViz AI assistant. **a**, Three PointillViz community tools on a mouse placenta and maternal–fetal interface section coloured by cell type (NOS, not otherwise specified). 1, *Interface Coherence*: boundary segments (white) between two cell types, and their coherence length against shuffled labels. 2, *Cell-Type Contact Network*: the most abundant cell types as nodes, sized by their number of cells, and arrows from a type to each type that takes at least 5% of its contacts (width, that share; colour, enrichment over the abundance of the type in contact). 3, *Cell-Type Percolation*: share of a cell type in its largest connected patch against linking distance, for putative maternal fibroblasts and NK cells, and random subsets (grey); on the tissue, colour is cell type and brightness patch size. **b**, Sections against the volume in a 3D imaging mass cytometry tumour, analysed whole and as virtual 20-*µ*m sections. Tissue Permeability, with stromal and endothelial cells as the barrier (green): T and B cells with no route from cell to cell to the epithelium (grey; tumour and myoepithelial cells) that avoids the barrier, in the volume, in their section, in both or in neither. Cell-Type Percolation: patch size in one section and in the volume, and share in the largest patch for five cell types (bars, volume; white marks, range and median of 15 sections). **c**, Outputs from two recorded AI assistant sessions on a Spatial-Mux-seq mouse brain section, with each question shown. Left, a spatial map of *Mbp* hotspots 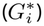 and a bar plot of hotspot pixels by cluster, produced with Expression Hotspots. Right, spatial maps of *Satb2* expression and chromatin signals at its locus, and a line plot relating each chromatin signal to expression across clusters (bands, 95% intervals). The agent wrote its own script for the second analysis. Its conclusion appears below.

**Supplementary Fig. 5.**
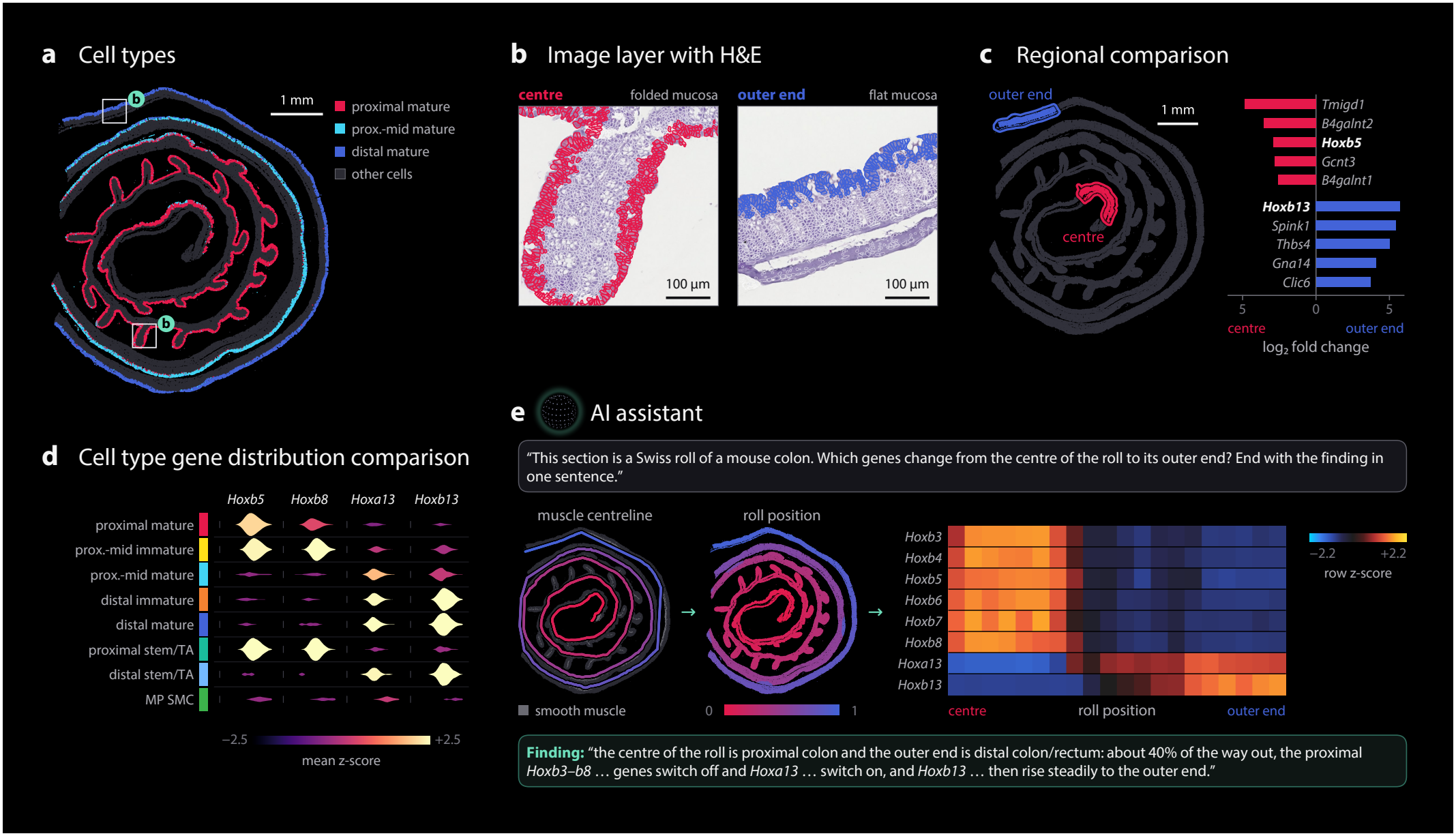
Mapping Hox gene expression along the proximal–distal axis of the mouse colon. **a**, Cell types: a mouse colon section prepared as a Swiss roll, with the three regional types of mature enterocytes in colour (grey, other cells). **b**, Image layer: H&E of a field at the centre and at the outer end of the roll with cell outlines, the mature enterocytes filled in their colour. **c**, Spatial map of two lassoed regions, at the centre (red) and at the outer end (blue) of the roll, and a bar plot of the five genes with the largest log_2_ fold change on each side (Hox genes in bold). **d**, Beeswarm plot of four Hox genes across eight cell types, generated with the *Beeswarm Plot* community tool. Symbol height indicates the fraction of cells expressing each gene, and colour indicates mean z-score. **e**, Recorded session of the AI assistant with the question shown. Results are drawn from its saved outputs: the centreline it traced through the smooth muscle, the roll position it gave each cell (0, centre; 1, outer end) and its heatmap of Hox genes along that position (row z-scores). Below, its closing sentence, the agent’s recorded conclusion.

**Supplementary Fig. 6.**
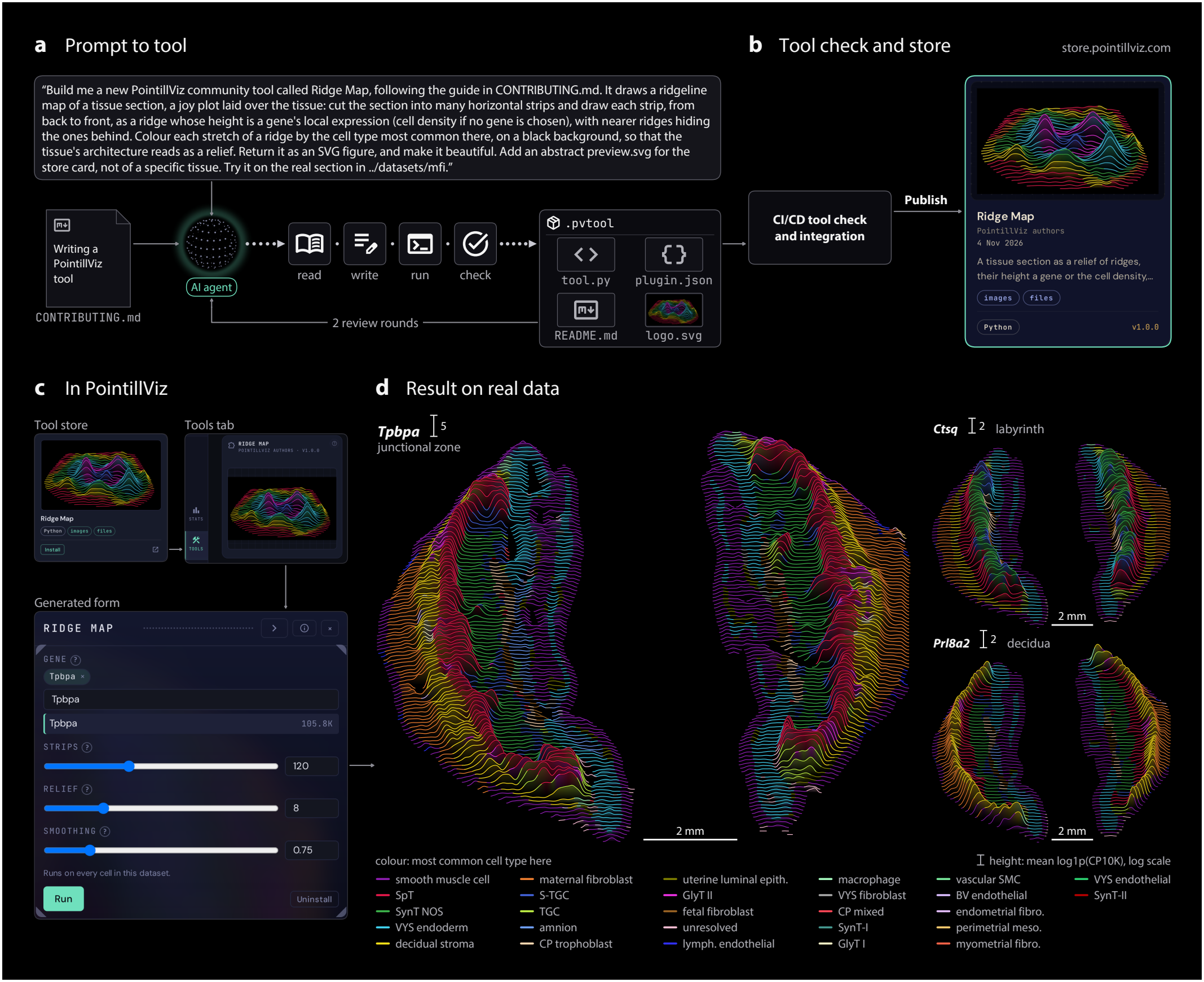
Creating a PointillViz community tool with an AI coding agent. **a**, Process of AI-assisted tool creation: the prompt describing the desired tool and the tool-writing guideline are given to the AI coding agent, and its actions (read, write, run, check) and the tool bundle it returned for a new tool, spatial Ridge Map, is shown. **b**, Tool check and store release: the bundle passes the registry’s automated checks and is published to the tool store through Continuous Integration and Continuous Deployment (CI/CD). **c**, In PointillViz (screenshots): the tool in the store, its launcher after installation and the form generated from its manifest. **d**, Ridge Map plots of *Tpbpa, Ctsq* and *Prl8a2* expression in a mouse placenta and maternal–fetal interface section. Each horizontal strip of tissue is drawn as a ridge whose height indicates local gene expression and whose colour indicates the most common cell type at that position (NOS, not otherwise specified).

**Supplementary Fig. 7.**
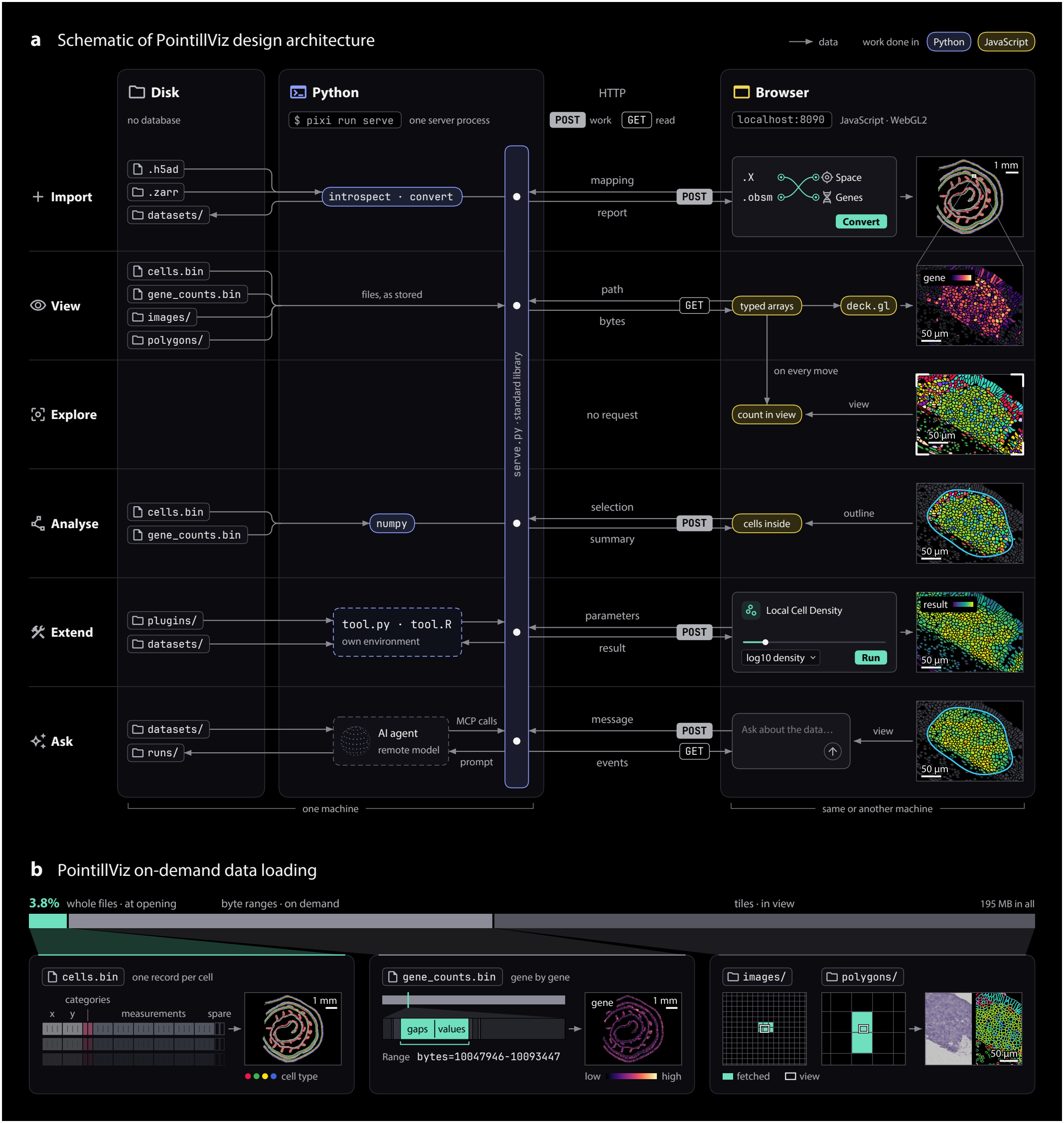
PointillViz software architecture and on-demand data loading. **a**, Schematic of the architecture: files on disk, one Python server process and the browser page (columns) in six kinds of work (rows), with what each sends and receives over HTTP. Blue, work done in Python; yellow, in JavaScript; dashed cards, processes started by the server (a PointillViz community tool or an AI agent). Spatial plots, the view of a mouse colon section after each row. **b**, On-demand data loading: the files read for one view of this dataset, divided into files fetched whole at opening, gene matrices read as byte ranges on demand, and image and outline tiles read for the current view (mint, what is fetched).

**Supplementary Fig. 8.**
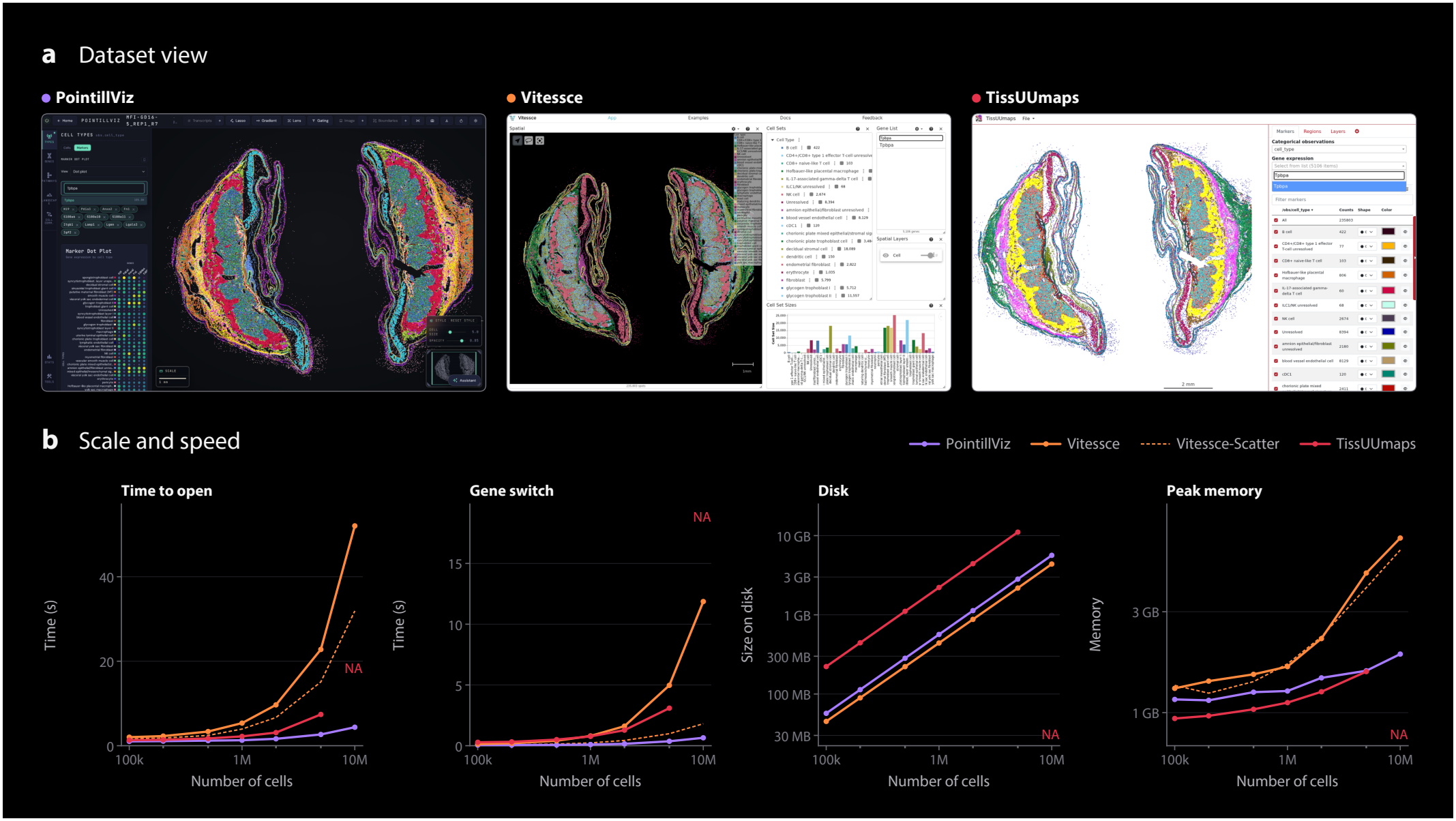
Performance comparison of PointillViz, Vitessce and TissUUmaps across dataset sizes. **a**, Screenshots of the three browsers on one mouse placenta and maternal–fetal interface section, cells coloured by cell type. **b**, Line plots of time to open a dataset, time to display a new gene, size on disk and peak memory against cell count (100,000 to 10 million cells, medians of three repeats). Dashed line, Vitessce’s scatterplot view mode of the same data; NA, a size the tool did not manage.

## Notes

https://pointillviz.com

### Competing Interest Statement

The authors have declared no competing interest.

## References

[1] M. S. Keller et al. “Vitessce: integrative visualization of multimodal and spatially resolved single-cell data”. In: Nature Methods 22.1 (2025), pp. 63–67.

[2] N. Pielawski et al. “TissUUmaps 3: Improvements in interactive visualization, exploration, and quality assessment of large-scale spatial omics data”. In: Heliyon 9.5 (2023), e15306.

[3] G. Palla et al. “Squidpy: a scalable framework for spatial omics analysis”. In: Nature Methods 19.2 (2022), pp. 171–178.

[4] J. G. Chen et al. “Giotto Suite: a multiscale and technology-agnostic spatial multiomics analysis ecosystem”. In: Nature Methods 22.10 (2025), pp. 2052–2064.

[5] M. Zhang et al. “Molecularly defined and spatially resolved cell atlas of the whole mouse brain”. In: Nature 624.7991 (2023), pp. 343–354.

[6] L. Kuett et al. “Three-dimensional imaging mass cytometry for highly multiplexed molecular and cellular mapping of tissues and the tumor microenvironment”. In: Nature Cancer 3.1 (2022), pp. 122–133.

[7] P. Guo et al. “Multiplexed spatial mapping of chromatin features, transcriptome and proteins in tissues”. In: Nature Methods 22.3 (2025), pp. 520–529.

[8] L. Moses and L. Pachter. “Museum of spatial transcriptomics”. In: Nature Methods 19.5 (2022), pp. 534–546.

[9] C. Megill et al. “cellxgene: a performant, scalable exploration platform for high dimensional sparse matrices”. In: bioRxiv (2021). Preprint. doi: 10.1101/2021.04.05.438318.

[10] CZI Cell Science Program et al. “CZ CELLxGENE Discover: a single-cell data platform for scalable exploration, analysis and modeling of aggregated data”. In: Nucleic Acids Research 53.D1 (2025), pp. D886–D900.

[11] 10x Genomics. Xenium Explorer. https://www.10xgenomics.com/support/software/xenium-explorer. Version 4.1.1. Software. 2025.

[12] I. Virshup et al. “anndata: Access and store annotated data matrices”. In: Journal of Open Source Software 9.101, 4371 (2024).

[13] L. Marconato et al. “SpatialData: an open and universal data framework for spatial omics”. In: Nature Methods 22.1 (2025), pp. 58–62.

[14] A. Janesick et al. “High resolution mapping of the tumor microenvironment using integrated single-cell, spatial and in situ analysis”. In: Nature Communications 14.1, 8353 (2023).

[15] V. Gandin et al. “Deep-tissue transcriptomics and subcellular imaging at high spatial resolution”. In: Science 388.6744, eadq2084 (2025).

[16] J. Schindelin et al. “Fiji: an open-source platform for biological-image analysis”. In: Nature Methods 9.7 (2012), pp. 676–682.

[17] C.-L. Chiu, N. Clack, and the napari community. “napari: a Python Multi-Dimensional Image Viewer Platform for the Research Community”. In: Microscopy and Microanalysis 28.S1 (2022), pp. 1576–1577.

[18] Y. Hao et al. “Dictionary learning for integrative, multimodal and scalable single-cell analysis”. In: Nature Biotechnology 42.2 (2024), pp. 293–304.

[19] S. Alber et al. “CellVoyager: AI CompBio agent generates new insights by autonomously analyzing biological data”. In: Nature Methods 23.4 (2026), pp. 749–759.

[20] H. Wang et al. “SpatialAgent: An autonomous AI agent for spatial biology”. In: bioRxiv (2025). Preprint. doi: 10.1101/2025.04.03.646459.

[21] L. A. Royer. “Omega — harnessing the power of large language models for bioimage analysis”. In: Nature Methods 21.8 (2024), pp. 1371–1373.

[22] C. Holdener and I. De Vlaminck. “Smoothie: efficient inference and integration of spatial co-expression networks from denoised spatial transcriptomics data”. In: Communications Biology 9.1, 459 (2026).

[23] K. B. Halpern et al. “Single-cell spatial reconstruction reveals global division of labour in the mammalian liver”. In: Nature 542.7641 (2017), pp. 352–356.

[24] Y. Wei et al. “Liver homeostasis is maintained by midlobular zone 2 hepatocytes”. In: Science 371.6532, eabb1625 (2021).

[25] S. Benhamouche et al. “Apc tumor suppressor gene is the ‘zonation-keeper’ of mouse liver”. In: Developmental Cell 10.6 (2006), pp. 759–770.

[26] T. Mayassi et al. “Spatially restricted immune and microbiota-driven adaptation of the gut”. In: Nature 636.8042 (2024), pp. 447–456.

[27] Y. Wang. “Deck.gl: Large-scale Web-based Visual Analytics Made Easy”. In: arXiv (2019). Preprint. arXiv: 1910. 08865.

[28] M. Linkert et al. “Metadata matters: access to image data in the real world”. In: Journal of Cell Biology 189.5 (2010), pp. 777–782.

[29] J. Moore et al. “OME-NGFF: a next-generation file format for expanding bioimaging data-access strategies”. In: Nature Methods 18.12 (2021), pp. 1496–1498.

[30] L. McInnes, J. Healy, and J. Melville. “UMAP: Uniform Manifold Approximation and Projection for Dimension Reduction”. In: arXiv (2018). Preprint. arXiv: 1802.03426.

[31] A. Subramanian et al. “Gene set enrichment analysis: A knowledge-based approach for interpreting genomewide expression profiles”. In: Proceedings of the National Academy of Sciences 102.43 (2005), pp. 15545–15550.

[32] A. Liberzon et al. “The Molecular Signatures Database Hallmark Gene Set Collection”. In: Cell Systems 1.6 (2015), pp. 417–425.

[33] A. S. Castanza et al. “Extending support for mouse data in the Molecular Signatures Database (MSigDB)”. In: Nature Methods 20.11 (2023), pp. 1619–1620.

[34] E. Ragueneau et al. “The Reactome Knowledgebase 2026”. In: Nucleic Acids Research 54.D1 (2026), pp. D673–D681.

[35] M. Ashburner et al. “Gene Ontology: tool for the unification of biology”. In: Nature Genetics 25.1 (2000), pp. 25–29.

[36] The Gene Ontology Consortium. “The Gene Ontology knowledgebase in 2026”. In: Nucleic Acids Research 54.D1 (2026), pp. D1779–D1792.

[37] D. Binns et al. “QuickGO: a web-based tool for Gene Ontology searching”. In: Bioinformatics 25.22 (2009), pp. 3045–3046.

[38] B. Yates et al. “Updates to HCOP: the HGNC comparison of orthology predictions tool”. In: Briefings in Bioinformatics 22.6 (2021), bbab155.

[39] I. Tirosh et al. “Dissecting the multicellular ecosystem of metastatic melanoma by single-cell RNA-seq”. In: Science 352.6282 (2016), pp. 189–196.

[40] F. A. Wolf, P. Angerer, and F. J. Theis. “SCANPY: largescale single-cell gene expression data analysis”. In: Genome Biology 19.1, 15 (2018).

[41] D. Dimitrov et al. “LIANA+ provides an all-in-one frame-work for cell–cell communication inference”. In: Nature Cell Biology 26.9 (2024), pp. 1613–1622.

[42] D. Türei et al. “Integrated intra- and intercellular signaling knowledge for multicellular omics analysis”. In: Molecular Systems Biology 17.3 (2021), e9923.

[43] Z. Li et al. “SpatialDM for rapid identification of spatially co-expressed ligand–receptor and revealing cell–cell communication patterns”. In: Nature Communications 14.1, 3995 (2023).

[44] V. Singhal et al. “BANKSY unifies cell typing and tissue domain segmentation for scalable spatial omics data analysis”. In: Nature Genetics 56.3 (2024), pp. 431–441.

[45] M. Reina-Campos et al. “ImmGenMaps, an open-source cartography of the immune system”. In: Nature Immunology 26.5 (2025), pp. 637–638.

